# Evolutionary Pressure for Alcohol Drinking Reshapes the Immune System and the Gut Microbiome

**DOI:** 10.64898/2026.12.01.768588

**Authors:** Katherine Motovilov, Sam Bazzi, Adriana Souto Pereira Nuncio, Matthew Petershack, Sean Pettit, Blaine Caslin, Angela Ozburn, R. Dayne Mayfield, Cole Maguire, Esther Melamed

## Abstract

As of 2023, 28.9 million people in the United States (US) have alcohol use disorder (AUD), making AUD a leading preventable cause of disability and death in the US. Binge drinking and drinking to intoxication are hallmarks of AUD that can be modeled using mice, but few mouse strains are capable of voluntarily drinking to high blood ethanol concentrations (BECs), comparable to those seen in humans with AUD. The High Drinking in the Dark (iHDID) mouse lines were developed as a genetic model for drinking to intoxication through selective breeding based on performance in the drinking in the dark (DID) procedure. Although gene expression signatures and compound testing have identified a role for brain immune signaling in iHDID binge-like drinking, little is known about how selective breeding may have affected their genetics, immunity, and gut microbiome. To address this question, we conducted whole genome sequencing, immune profiling, and 16S rRNA sequencing of fecal samples. Whole genome sequencing demonstrated multiple insertion and deletion mutations that were enriched in pathways involved in immune function, in both iHDID-1 and iHDID-2 mice. We also found perturbations in immune cell composition, serum cytokine concentrations, and behavioral responses following immune challenge in the iHDID mouse lines. Finally, we observed that iHDID mice have heightened alpha diversity and distinct shifts in gut microbial composition. Overall, our results demonstrate that iHDID mice have key mutations in immune genes which correlate with functional changes in the adaptive and innate immune systems, as well as gut microbial composition and diversity. Our findings suggest underlying differences in immunity and gut microbial composition may play a role in the risk of developing AUD and other substance use disorders.

## Introduction

Alcohol Use Disorder (AUD) is extremely prevalent, affecting 1 in 10 Americans^1^, and is known to result from a combination of genetic and environmental risk factors^2–4^. Environmental factors contributing to the development of AUD, such as early life stress, childhood trauma, social influences, and socioeconomic status have been well characterized^5–7^. However, less work has been done to understand the genetic factors underlying AUD, despite them accounting for approximately 50% of AUD risk^3^.

Binge drinking and drinking to intoxication are hallmarks of AUD, but few mouse strains are capable of voluntarily drinking to high blood ethanol concentrations (BECs), comparable to those seen in humans with AUD. To address this gap, two distinct High Drinking in the Dark (HDID) mouse lines (iHDID-1 and iHDID-2) were selectively bred (from the genetically diverse HS/Npt mice) for high BECs achieved during a drinking in the dark procedure by Crabbe and colleagues, creating two novel mouse strains, serving as genetic models for voluntary binge-like drinking^8^.

AUD is often linked to organ damage in the liver, heart, and brain, however, recent studies have also implicated immune dysregulation in AUD^9,10^. For example, heavy chronic alcohol use can impair responses to vaccinations, as well as increase risk of developing bacterial infections and multiple cancers^9,10^. However, the mechanisms underlying these immunological changes in AUD remain elusive. While iHDID mice have been previously used to study brain gene expression changes and investigate various pharmacological compounds for the potential treatment of AUD^11–20^, few studies have investigated how the peripheral immune systems of iHDID animals were shaped by the evolutionary pressure for attaining heightened BECs. Yet, it is known that both innate and adaptive peripheral immune systems are compromised in AUD^9,10^. Thus, studying peripheral immune alterations in iHDID mice could shed light into AUD pathophysiology and the underlying mechanisms linking genetic predisposition to alcohol consumption and immune system dysfunction.

One emerging link between AUD and immune dysregulation is the gut microbiome, a complex network of trillions of microorganisms, which plays a critical role in immune system development, pathogen resistance, metabolic regulation, and central nervous system (CNS) modulation^21–23^. As chronic heavy alcohol consumption is known to cause gut dysbiosis (imbalance of the gut microbiome) and the gut microbiome contributes to the development and maturation of the immune system^24,25^, alcohol-induced gut dysbiosis may represent a key mechanistic pathway linking chronic alcohol exposure to the immune deficits observed in AUD.

Despite the potential role of the gut microbiome in modulating immune responses to alcohol, there has been no characterization of the iHDID gut microbiome to date.

To elucidate the effects of selective breeding for drinking to intoxication on the peripheral immune system and the gut microbiome in iHDID mice, we employed whole genome sequencing, immune cell phenotyping, cytokine multiplexing, behavioral assessments, and microbiome analysis (Figure 1). These approaches revealed significant genetic, gut microbial, and functional immune perturbations in both the iHDID-1 and iHDID-2 mice, suggesting independently emerging immune dysfunction and shifts in gut microbial populations may contribute to their altered drinking behavior. Further, our findings indicate that gut microbial and associated immune system alterations may play a more central role in AUD pathophysiology than previously recognized.

**Figure 1.**
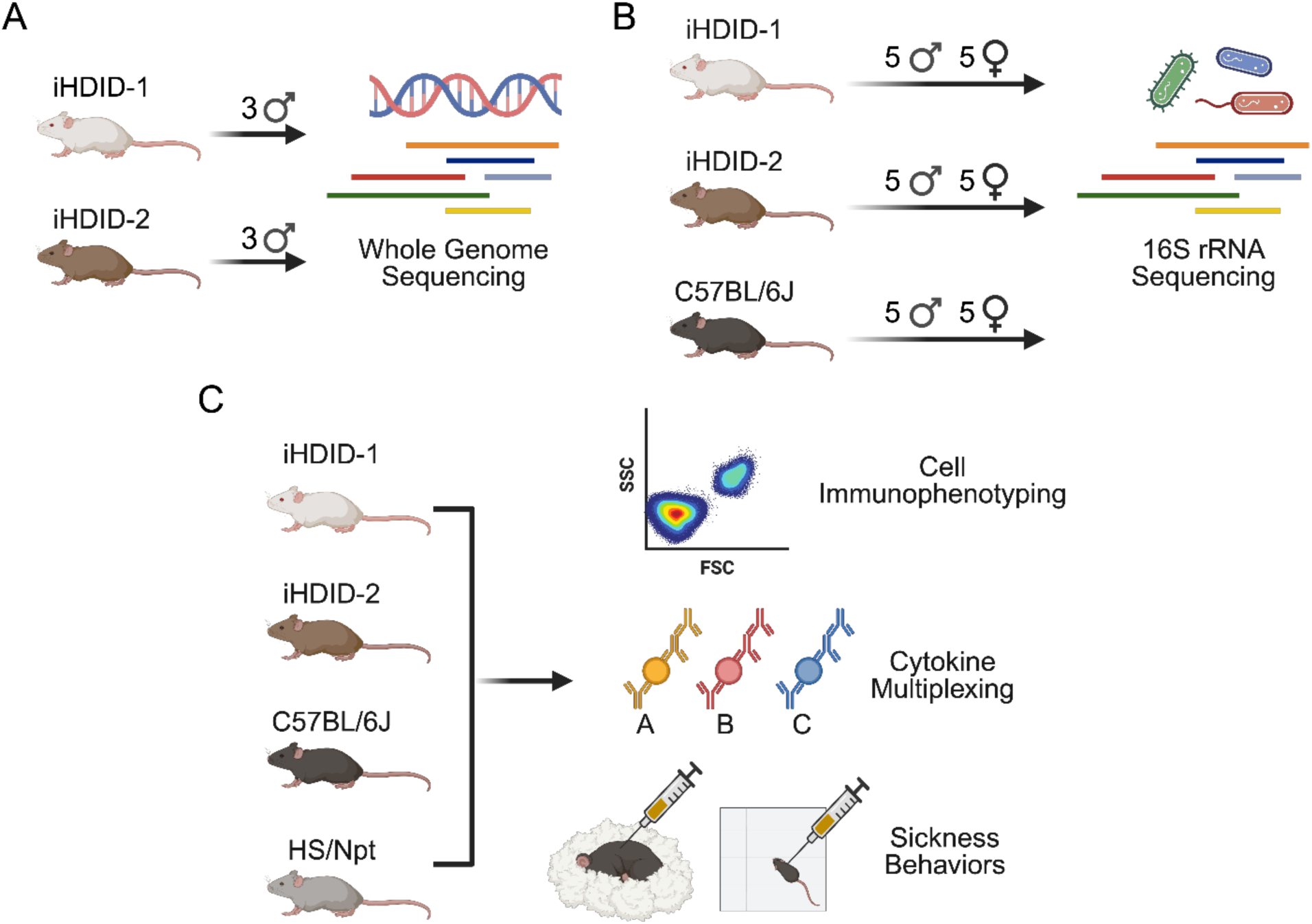
Experimental Overview. **A)** Three males from the iHDID-1 line and three males from the iHDID-2 line underwent whole genome sequencing. **B)** Additionally, fecal samples from five males and five females from each of the iHDID1, iHDID-2, and C57BL/6J strains were collected to undergo 16S rRNA sequencing. **C)** All four strains, iHDID-1, iHDID-2, HS/Npt, and C57BL/6J (males and females) were compared to one another based on their immune cell compositions via flow cytometry of splenocytes, circulating cytokine levels via serum cytokine multiplexing, and sickness behavior responses. Sickness behavior was assessed via nesting performance and total distance traveled in a locomotor session before and after immune challenge with complete Freund’s adjuvant (CFA).

## Methods

### Animals

We utilized male and female mice across four strains: C57BL6/J, HS/Npt, iHDID-1, and iHDID-2. Of note, the iHDID lines are no longer under selection and the colony has been inbred for genetic stability and ease of sharing with other investigators at the VA Portland Health Care System (AA013519, I01BX006570, AA010760), which provided the HS/Npt, iHDID-1, and iHDID-2 mice used in this study. C57BL6/J mice were bred at UT Austin from Jackson Laboratory breeding stock (#000664; Augusta, ME). Mice were group-housed in modified barrier cages (up to five mice per cage) with LabDiet PicoLab Rodent Diet 5053 (Richmond, IN) and BioFresh Performance Bedding (Schoolcraft, MI) under a 12-hour light/dark cycle (lights on at 7:00AM, off at 7:00PM). All animal studies were approved by the University of Texas at Austin Institutional Animal Care and Use Committee (Animal Use Protocol 2023-00096).

### Whole Genome Sequencing

Mice were anesthetized with isoflurane and euthanized via thoracotomy prior to liver collection. DNA was extracted from 25 mg of liver for three iHDID-1 and three iHDID-2 males using the Qiagen DNeasy Blood & Tissue Kit (69504; Germantown, MD). Whole genome sequencing of the extracted DNA was performed using a NovaSeq SP by the Genomic Sequencing and Analysis Facility (GSAF) at UT Austin, Center for Biomedical Research Support (RRID: SCR_021713). DNA was fragmented with Covaris S2 shearing. Libraries were prepared at the GSAF UT Austin according to manufacturer’s instructions for the NEBNext Ultra II DNA kit (E7645; Ipswich, MA). Libraries were quantified using the Thermofisher Quant-it PicoGreen dsDNA assay (P32705; Waltham, MA) and pooled equally for subsequent size selection at 350-550bp on a 2% gel using the Sage Science Blue Pippin (NC1148993; Beverly, MA). The final DNA pools were checked for size and quality with the Agilent Bioanalyzer High Sensitivity DNA Kit (5067-4626; Santa Clara, CA) and their concentrations were measured using the Roche KAPA SYBR Fast qPCR kit (50-196-5245; Basel, Switzerland). Samples were then sequenced on the Illumina NovaSeq SP (San Diego, CA) instrument with paired-end, 150-bp reads. Computational analyses were performed using the Biomedical Research Computing Facility at UT Austin, Center for Biomedical Research Support (RRID: SCR_021979).

In analysis of the iHDID-1 and iHDID-2 genomes, single nucleotide polymorphisms (SNPs) and insertion deletion mutations (indels) that were homozygous in all animals and reached ≥10X coverage were used for analysis. The genomes of the eight founding strains were retrieved from the Mouse Genomes Project to identify mutations that originated in the founding strains or were *de novo*^26,27^. For enrichment of these mutations, hypergeometric testing was performed using Meta-scape to identify significant GO and KEGG pathways for both iHDID-1 and iHDID-2 separately, as well as their shared mutations. For all multi-group comparisons, the non-parametric Kruskal-Wallis test was used to calculate significance. For pairwise comparisons, the non-parametric Wilcoxon rank-sum test was used to calculate significance, with p-values corrected using the Benjamini-Hochberg correction procedure.

### Splenocyte Isolation and Flow Cytometry

Approximately 3 hours into the light cycle, mice were anesthetized with isoflurane and euthanized via thoracotomy before blood was collected via cardiac puncture and spleens were removed and placed in phosphate buffered saline (PBS) at 4°C (n=5 males, 5 females per strain). Spleens were processed into single-cell suspensions by mechanically homogenizing the tissue through a 40 µm mesh screen. Red blood cells were lysed using 1 mL Sigma Aldrich Red Blood Cell Lysis Buffer (11814389001; Burlington, MA) for 1 minute, followed by washing and cell counting. Aliquots of 1 × 10⁶ cells were transferred to 5 mL flow cytometry tubes for staining. For surface staining, 100 μL of cell surface marker antibody cocktail (Supplemental Table 1) was added and samples were incubated for 30 minutes at 4°C in darkness. Following three washes with flow wash buffer (PBS containing 2% FBS and 5 mM EDTA), cells were fixed and permeabilized with 1 mL FoxP3 Fixation/Permeabilization solution (eBioscience FoxP3/Transcription Factor Staining Buffer Set, 00-5523-00; San Diego, CA) for 30 minutes at 4°C in darkness. After washing, cells were resuspended in 2 mL Permeabilization Buffer and stained with intracellular marker antibody cocktail (Supplemental Table 1) for 30 minutes at room temperature in darkness. Samples were washed twice, resuspended in flow wash buffer, and analyzed on a Cytek Aurora spectral flow cytometer. Data analysis was performed using BD Biosciences FlowJo v10.9.0 (San Jose, CA). Flow cytometry proportions exported from FlowJo v10.9.0 were assessed using pairwise Wilcoxon rank-sum tests with FDR adjustment. Males and females were pooled for analyses.

### Serum Collection and Cytokine Multiplexing

Blood samples were collected via terminal cardiac puncture (n=5 males, 5 females, per strain), occurring in the morning ∼3 hours into the light cycle. Blood samples were allowed to clot for 20 minutes at room temperature, then transferred to ice. Clotted samples were centrifuged at 2,000 RCF for 10 minutes at 4°C to separate serum, which was immediately stored at -80°C. 32 cytokines (Supplemental Table 2) were measured in 50 uL of undiluted mouse serum using Eve Technologies Cytokine/Chemokine 32-Plex Discovery Assay, which employs Luminex xMAP® technology^28^. Standard curves were generated for each analyte by Eve Technologies. Differences for individual cytokines between strains were evaluated by a Wilcoxon rank sum test with Benjamini Hochberg corrections. Males and females were pooled for analyses.

### Immune Challenge

Mice received subcutaneous injections of 50 µL of 4 mg/mL complete Freund’s adjuvant (CFA), which was prepared by dissolving 100 mg of heat-killed *Mycobacterium tuberculosis* (BD Biosciences, 231141; San Jose, CA) into 25 mL of incomplete Freund’s adjuvant (BD Biosciences, 210486; San Jose, CA). CFA was administered as two 25 μL injections, one at each forelimb. CFA administration took place in the morning, approximately 3 hours into the light cycle.

### Sickness Behavior Assays

Two behavioral tasks, nesting and generalized locomotor assay, were used to assess sickness behavior following CFA challenge across four strains of mice (C57BL6/J (n=14 males, 13 females), HS/Npt (n= 9 males, 14 females), iHDID-1 (n= 10 males, 10 females), and iHDID-2 (n=15 males, 10 females)). For both behavioral tasks, baseline performance was measured approximately 1 week prior to CFA administration. Post-CFA assessments were conducted at one day following CFA administration and repeated for up to one week for nesting analysis. Mice were weighed daily throughout the experiment (Supplemental Figure 1). Males and females were pooled for analyses.

#### Nesting assay

Mice were singly housed overnight during the 12-hour dark cycle with pre-weighed nestlets. Nesting behavior was scored on a 1-5 scale based on nestlet utilization and nest construction: 1: >90% of nestlet weight remaining, 2: 50-90% of nestlet weight remaining, 3: 10-50% of nestlet weight remaining, 4: less than 10% of nestlet weight remaining and a flat nest constructed, 5: less than 10% of nestlet weight remaining and a round nest with walls constructed^29^.

#### Generalized locomotor assay

Mice were placed into the locomotor apparatus, modified from a place preference arena as previously described^30^, for 30-minute sessions during the light cycle, with mice acclimated to the room for 30 minutes prior to each session. Total distance traveled over the 30-minute period was measured in each session by Med Associates software. The locomotor assay was conducted in the morning, beginning approximately 3 hours into the light cycle.

### Microbiome Collection and DNA Extraction

Fresh fecal samples were collected from individual mice and stored at −80 °C until further processing. Bacterial genomic DNA was extracted using the QIAamp PowerFecal Pro DNA Kit (51804; Germantown, MD), following the manufacturer’s instructions.

### 16S rRNA Gene Library Preparation and Sequence Analysis

Library preparation for 16S rRNA sequencing was performed using a two-step, gene-specific PCR protocol. The V4 hypervariable region of the 16S rRNA genes was amplified using the following primers: V4F_517_17 (5′-GCC AGC AGC CGC GGT AA-3′) and V4R_ 805_19 (5′-GAC TAC CAG GGT ATC TAA T-3′)^31^. Sequencing was conducted on the Illumina MiSeq platform using paired-end 250 bp reads (PE250; San Diego, CA). Library preparation and 16S rRNA sequencing was performed at the Genomic Sequencing and Analysis Facility at UT Austin, Center for Biomedical Research Support (RRID# SCR_021713). Sequencing data were processed in Qiime2 (2023.7)^32^ using DADA2^33^ to denoise, and the GreenGene (2022-10)^34^ classifier to assign taxonomy. The read counts were fractionated over the total read counts of each sample to get a representative percent relative abundance.

Alpha diversity was quantified using Faith phylogenetic diversity and compared between groups with Wilcoxon rank-sum tests and Benjamini-Hochberg adjustments. Beta diversity was assessed using Jaccard dissimilarities to characterize community structure and visualized using Principal Coordinates Analysis (PCoA). Taxa-level relative abundances between strains were compared using pairwise Wilcoxon rank-sum tests. All statistical analyses and data visualization were performed in R (v 4.5.0) using phyloseq, tidyverse, vegan, rstatix, ggplot2, ggpubr, and ggbeeswarm. Males and females were pooled for analyses.

## Results

### Genome Sequencing Reveals Enrichment of Immune Gene Mutations in iHDID Animals

Whole genome sequencing of iHDID-1 and iHDID-2 lines revealed a markedly elevated proportion of C57Bl/6 derived insertion deletion mutations (indels) (23.9% and 24.5%, respectively) compared to the other seven founding mouse strains (A, AKR, BALB/c, C3H/He, CBA, DBA/2, and LP; ∼11-12%), which is notable considering the C57Bl/6’s tendency towards heightened drinking compared to the other founding strains^35^ (Figure 2A). Analysis of single nucleotide polymorphisms (SNPs) revealed a similar C57Bl/6 enrichment pattern in iHDID animals (16.6% and 18.4% for iHDID-1 and iHDID-2, respectively) (Figure 2A). Despite independent selection, the two iHDID lines demonstrated substantial genomic concordance, sharing 56.7-64.1% of SNPs and 46.0-51.6% of indels between the iHDID lines (Figure 2B). Additionally, *de novo* mutations in the iHDID lines comprised a larger proportion of indels (8.6% and 7.7% of all indel events) relative to SNPs (∼0.1% of all SNPs). Notably, multiple *de novo* indels were shared between iHDID-1 and iHDID-2, likely indicative of a mutation selected out of the HS/Npt stock.

**Figure 2.**
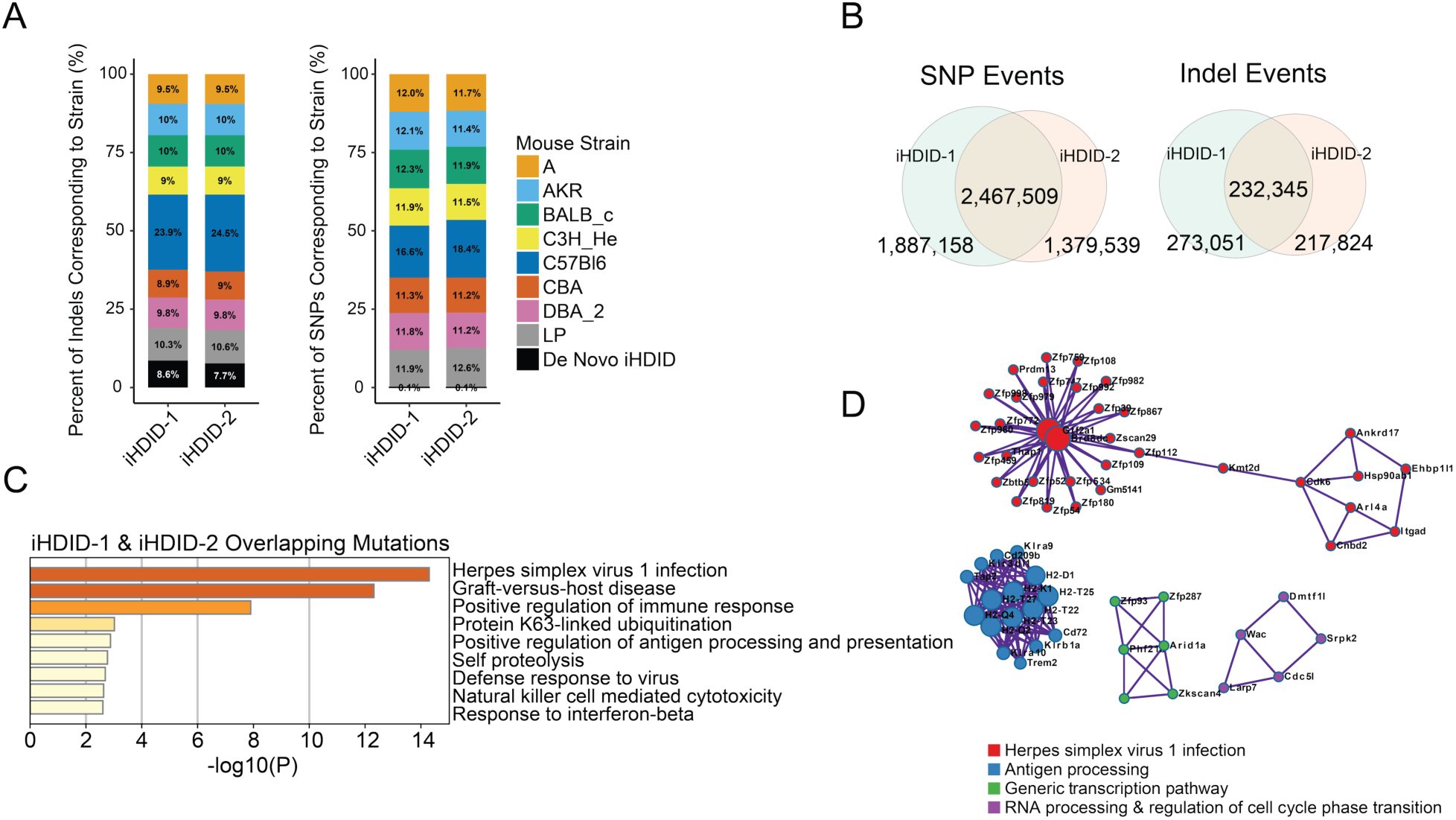
iHDID Genome Demonstrates Selective Perturbation to Immune Genes. **A)** Percent of Indels (left) and SNPs (right) found in iHDID-1 and iHDID-2 corresponding to the original founding laboratory strains. **B)** Venn diagram of SNP (left) and indel (right) events for iHDID-1 and iHDID-2. **C)** Pathways enrichment for shared iHDID-1 and iHDID-2 mutations. **D)** Network enrichment plot of shared iHDID-1 and iHDID-2 mutations. Meta-scape used for enrichment analyses in (C and D).

We next analyzed genes harboring frameshift, non-frameshift, start loss, and stop gain mutations through enrichment analysis, which revealed significant overrepresentation of immune pathways in both iHDID lines (iHDID-1, Supplemental Figure 2A; iHDID-2, Supplemental Figure 2B) and in mutations shared between strains (Figure 2C). Network analysis of mutated genes identified concentrated mutations within key biological pathways, including Herpes simplex virus 1 infection, antigen processing, generic transcription pathways, and RNA processing and regulation of cell cycle phase transition (Figure 2D). Notably, we see that many of the shared iHDID-1 and iHDID-2 mutations occur in genes encoding zinc finger proteins, transcription factors serving as key modulators of interferon responses.

### iHDID Mouse Lines Exhibit Distinct Baseline Immune Cell Phenotypic Compositions

We compared immune cell proportions across four strains: iHDID-1, iHDID-2, HS/Npt (the iHDID founding line), and C57BL/6J (as C57BL/6 are one strain bred into the HS/Npt population and are the predominant strain used in murine alcohol research^36^), revealing distinct immune cell phenotypes (Figure 3A). No significant between-strain differences were detected in either CD11b+ or CD3+ cell proportions (Figure 3B-C). However, iHDID-1 and iHDID-2 mice exhibited significant alterations in T cell subset distributions compared to HS/Npt and C57BL/6J strains, with significantly increased proportions of CD4+ T (helper) cells ((p=0.0024) for iHDID-1 vs HS/Npt, (p=0.000368) iHDID-1 vs C57BL/6J, (p=0.000364) iHDID-2 vs HS/Npt, and (p=0.000364) iHDID-2 vs C57BL/6J; Figure 3D) and reduced fractions of CD8+ (cytotoxic) T cells ((p=0.00024) for iHDID-1 vs HS/Npt, (p=0.000273) iHDID-1 vs C57BL/6J, (p=0.000273) iHDID-2 vs HS/Npt, and (p=0.000273) iHDID-2 vs C57BL/6J; Figure 3E). This T cell subset imbalance was most pronounced in iHDID-2 animals (p= 0.000364 CD4+ iHDID-1 vs iHDID-2, and p=0.000273 CD8+ iHDID-1 vs iHDID-2). Beyond shifts in T cell subset proportions, iHDID animals displayed altered T cell activation states characterized by differential PD-1 expression, a T cell activation/exhaustion marker^37,38^. iHDID-2 mice exhibited significantly reduced proportions of PD-1+ CD4+ T cells relative to C57BL/6J (p=0.00078), HS/Npt (p=0.003), and iHDID-1 mice (p=0.004), with iHDID-1 mice showing a similar trend, but only reaching a significant decrease when comparing to C57BL/6J (p=0.0345) (Figure 3F). Conversely, the proportion of CD8+ T cells expressing PD-1 was significantly higher in the iHDID-2 group relative to every other strain (C57BL/6J, HS/Npt, iHDID-1; (p=0.002286, 0.002286, 0.004)) (Figure 3G).

**Figure 3.**
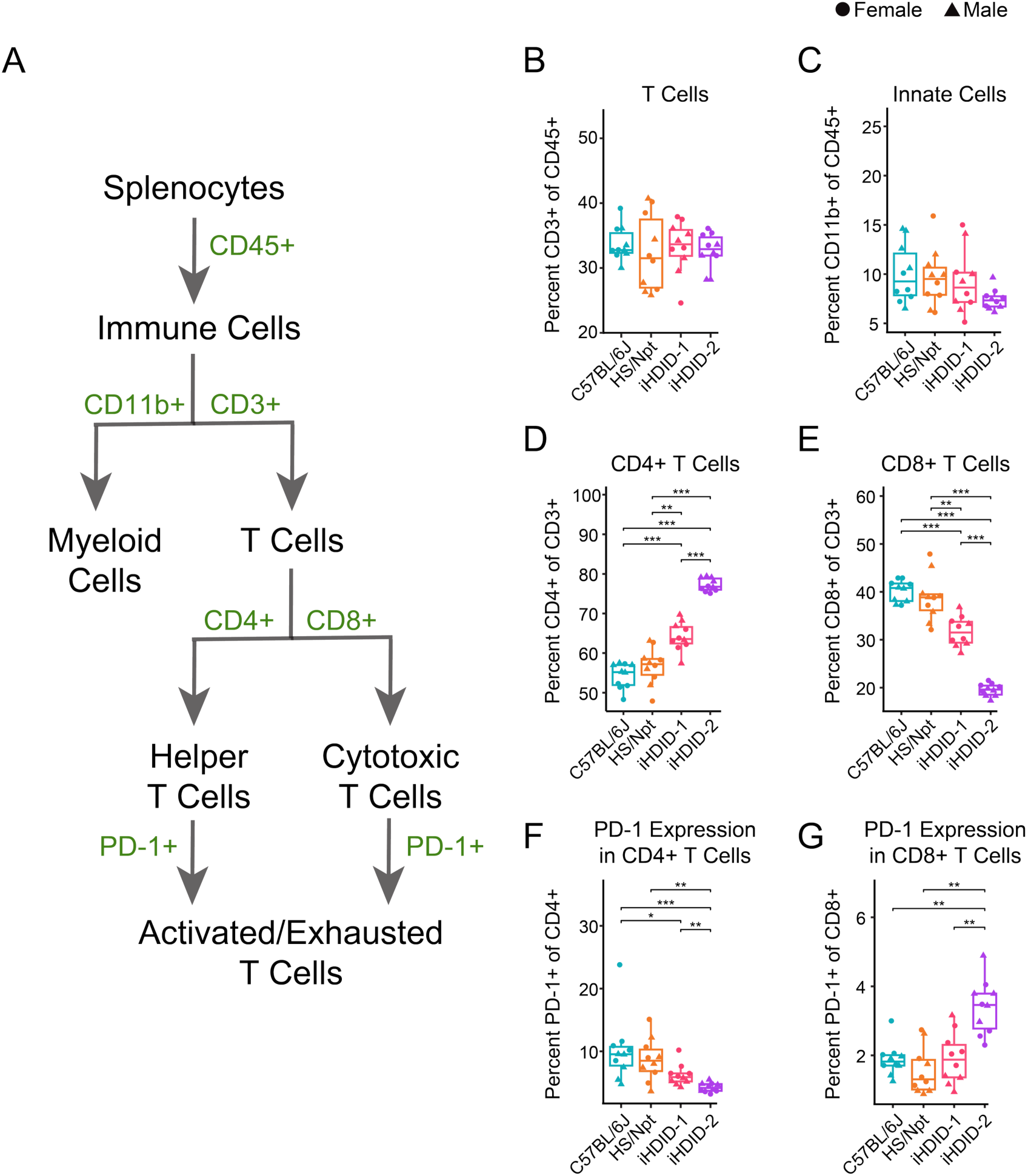
iHDID splenocytes demonstrate significant shifts in their immune cell population proportions as compared to HS/Npt and C57Bl/6J mice. **A)** Diagram for the differentiation of immune cell phenotypes from splenocyte samples. **B)** Frequency of CD45+ leukocytes expressing T cell marker CD3. **C)** Frequency of CD45+ leukocytes expressing innate immune cell marker CD11b. **D)** T cells that express CD4 and **E)** CD8. Frequency of **F)** CD4+ and **G)** CD8+ T cells that express activation/exhaustion marker PD-1. Pairwise Wilcoxon tests were used to evaluate significance, *p<0.05 **p<0.01 ***p<0.001 ****p<0.0001.

### iHDID Mouse Lines Have Perturbations in Circulating Serum Cytokine Concentrations

To quantify circulating cytokine concentrations, serum was isolated from mouse blood and analyzed using a 32 cytokine/chemokine multiplex assay (Eve Technologies, Calgary, AB) (Supplemental Table 2).

Eotaxin was lowest in iHDID-2 mice relative to all other strains, reaching significance when comparing to iHDID-1 and C57BL/6J mice (p=0.003, 0.00078) (Figure 4A). Further, C57BL6/J mice had significantly higher baseline levels of eotaxin relative to all other strains (HS/Npt, HDID1, HDID2; (p=0.00078, 0.006, 0.00078)). CXCL1 was significantly higher in C57BL6/J mice relative to iHDID-1 (p=0.00195), as well as to HS/Npt mice (p=0.006) (Figure 4B). Similarly, iHDID-2 mice had significantly elevated CXCL1 relative to iHDID-1 mice (p=0.046). IL-17 was significantly lower in the iHDID-1s relative to all other strains (C57BL6/J, HS/Npt, iHDID-2; (p=0.02, 0.012, 0.02)) (Figure 4C). HS/Npt mice had the highest baseline level of CXCL9. C57BL6/J mice had significantly elevated IL-1a relative to iHDID-1 (p=0.006) and HS/Npt (p=0.006) mice, though they did not significantly differ from iHDID-2 (Figure 4E). IL-12p40 was significantly higher in iHDID-2 mice than iHDID-1 mice (p=0.03). Circulating concentrations of IL-12p40 in iHDID-1 animals were also significantly lower than in C57BL/6J mice (p=0.03) (Figure 4F).

**Figure 4.**
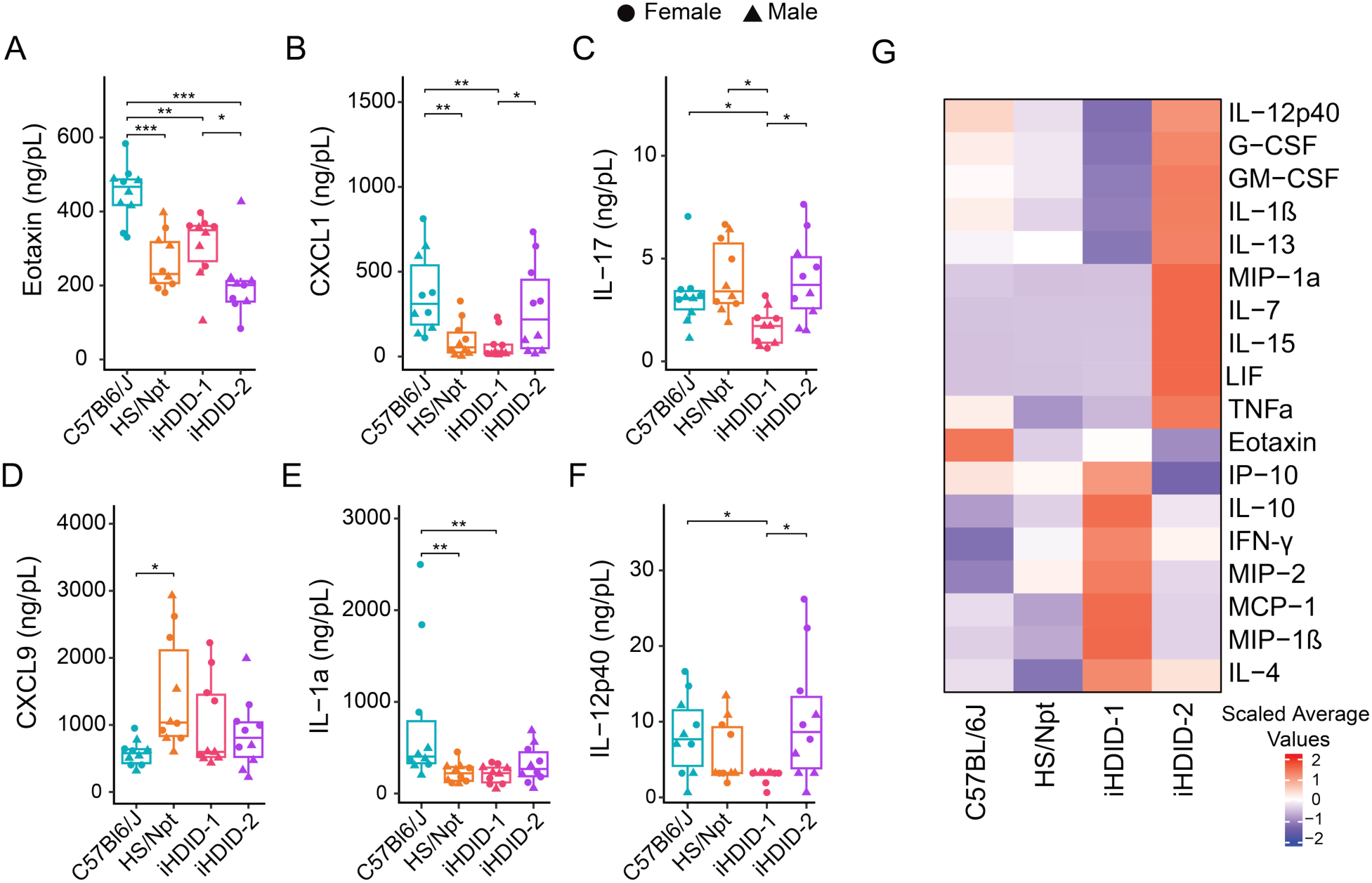
iHDIDs show significant perturbations in serum cytokine levels compared to HS/Npt and C57BL/6J mice. Blood serum levels of **A)** eotaxin, **B)** CXCL1, **C)** IL-17, **D)** CXCL9, **E)** IL-1a, and **F)** IL-12p40 across the four mouse strains. **G)** Heatmap of z-scored cytokine levels for all strains. Pairwise Wilcoxon tests were used to evaluate significance, *p<0.05 **p<0.01 ***p<0.001 ****p<0.0001.

Quantification of z-scaled average values demonstrated that iHDID-1 and iHDID-2 mice have elevations in distinct subsets of cytokines at baseline compared to control strains (Figure 4G). Specifically, iHDID-1s had heightened levels of IL-4, MIP-1B, MCP-1, MIP-2, IFN-g, IP-10, and IL-10. Meanwhile, iHDID-2s showed increased circulating concentrations of TNF-a, LIF, IL-15, IL-7, MIP-1a, IL-13, IL-1B, GM-CSF, G-CSF, and IL-12p40.

### iHDID Mice Demonstrate Prolonged Sickness Behaviors Following Immune Challenge

To evaluate functional outcomes of observed immune perturbations in iHDID mice, we examined behavioral changes during sickness in all four strains. To achieve this, we performed an immune challenge with CFA, paired with quantification of nesting and general locomotion in a generalized locomotor assay, two behavioral measures that permit quantifiable responses in a mouse’s perturbation from baseline, instinctual tasks.

C57BL6/J, iHDID-1, and iHDID-2 mice exhibited a significant reduction in their nesting performance (p=0.00016, 0.018, 3.27e-05) (Figure 5C-D) and total distance traveled during a 30-minute locomotor session (p=2.98e-08, 1.91e-06, 5.96e-07) one day following immune challenge (Figure 5A). HS/Npt mice, however, did not demonstrate a decrease in their performance in either task (Figure 5A,C-D).

**Figure 5.**
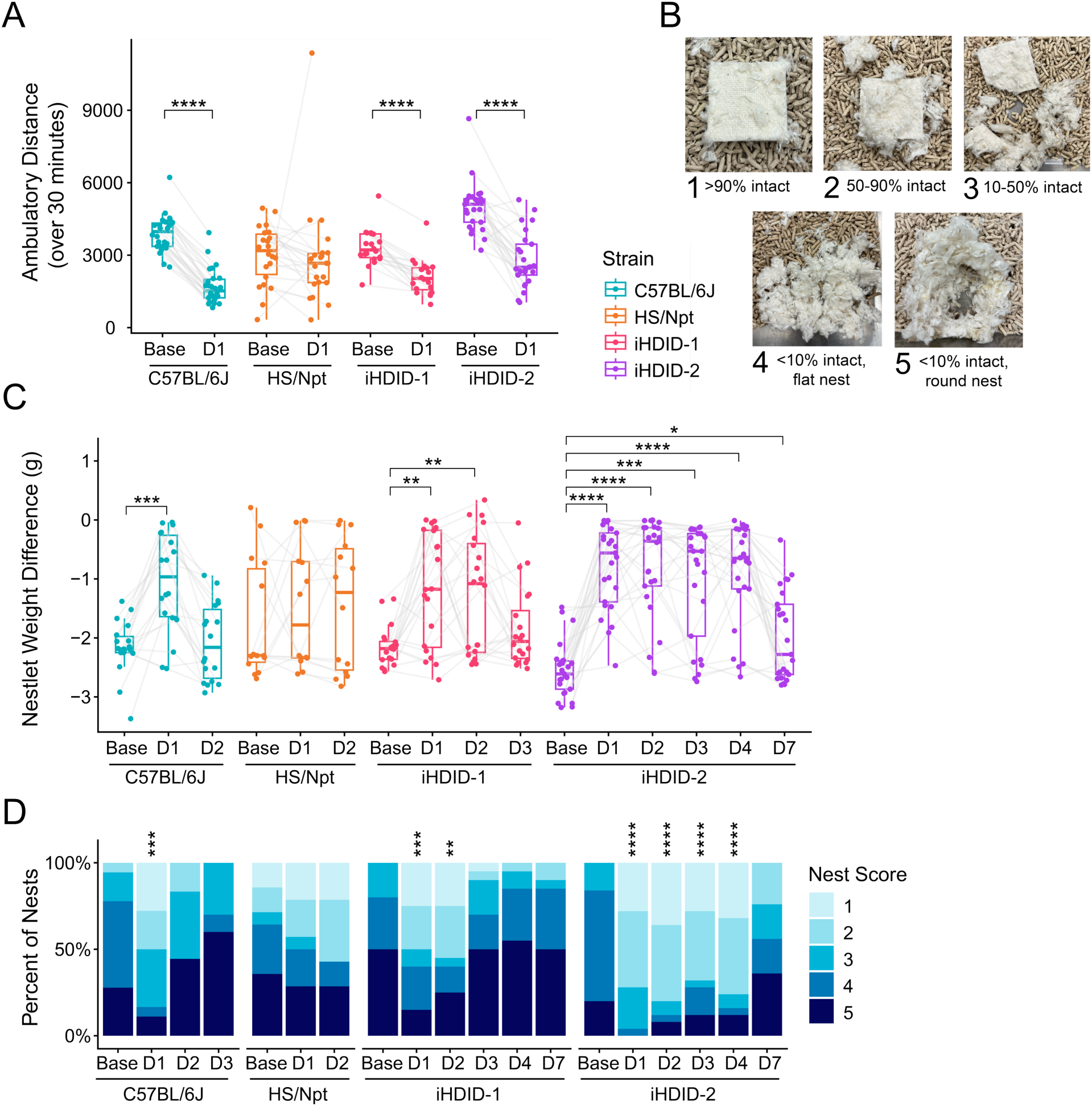
iHDID-1 and iHDID-2 mice take longer to return to baseline nesting performance following immune challenge. **A)** Total distance traveled in a 30-minute locomotor session before CFA administration and one day after. **B)** Diagram for nest scoring criteria. **C)** Mass (g) of nestlet shredded in an overnight nesting session before (Base = baseline) and after immune challenge with CFA (D1 = one day after CFA administration). **D)** Nest score distributions before and after immune challenge, with significance referring to difference from baseline (Base). Wilcoxon rank sum tests were used to evaluate significance, with Benjamini–Hochberg corrections applied, *p < 0.05,**p < 0.01, and ***p < 0.001.

Nesting performance was evaluated for up to one week following immune challenge (with a new nestlet given each night), with C57BL6/J mice recovering by day 2, as determined by nesting score distributions no longer significantly differing from baseline performance (Figure 5D). Meanwhile, iHDID-1 and iHDID-2 mice recovered later, with iHDID-2 mice returning to baseline nesting performance by day 7 and iHDID-1 mice by day 3 (Figure 5D).

### iHDID Mice Have a Unique Gut Microbial Composition When Compared to C57BL/6J

Given the importance of the gut microbiome in the development and maturation of the innate and adaptive immune systems^25,39–41^, we utilized 16S rRNA sequencing to compare baseline gut microbiome compositions in C57BL/6J, iHDID-1, and iHDID-2 animals. Here, we hypothesized that the gut microbiome may contribute to observed differences in immune makeup and response between these strains.

PCoA demonstrated shifts in beta diversity between all three strains, with iHDIDs notably separating from C57BL/6J along axis 1 (Fig 6A). Further, all strains cluster independently by sex, although this separation was most stark in C57BL/6J samples. Faith PD analysis demonstrated significant elevations in alpha diversity in both the iHDID-1 (p=0.001) and iHDID-2 (p=0.026) strains compared to C57BL/6J (Fig 6B).

**Figure 6.**
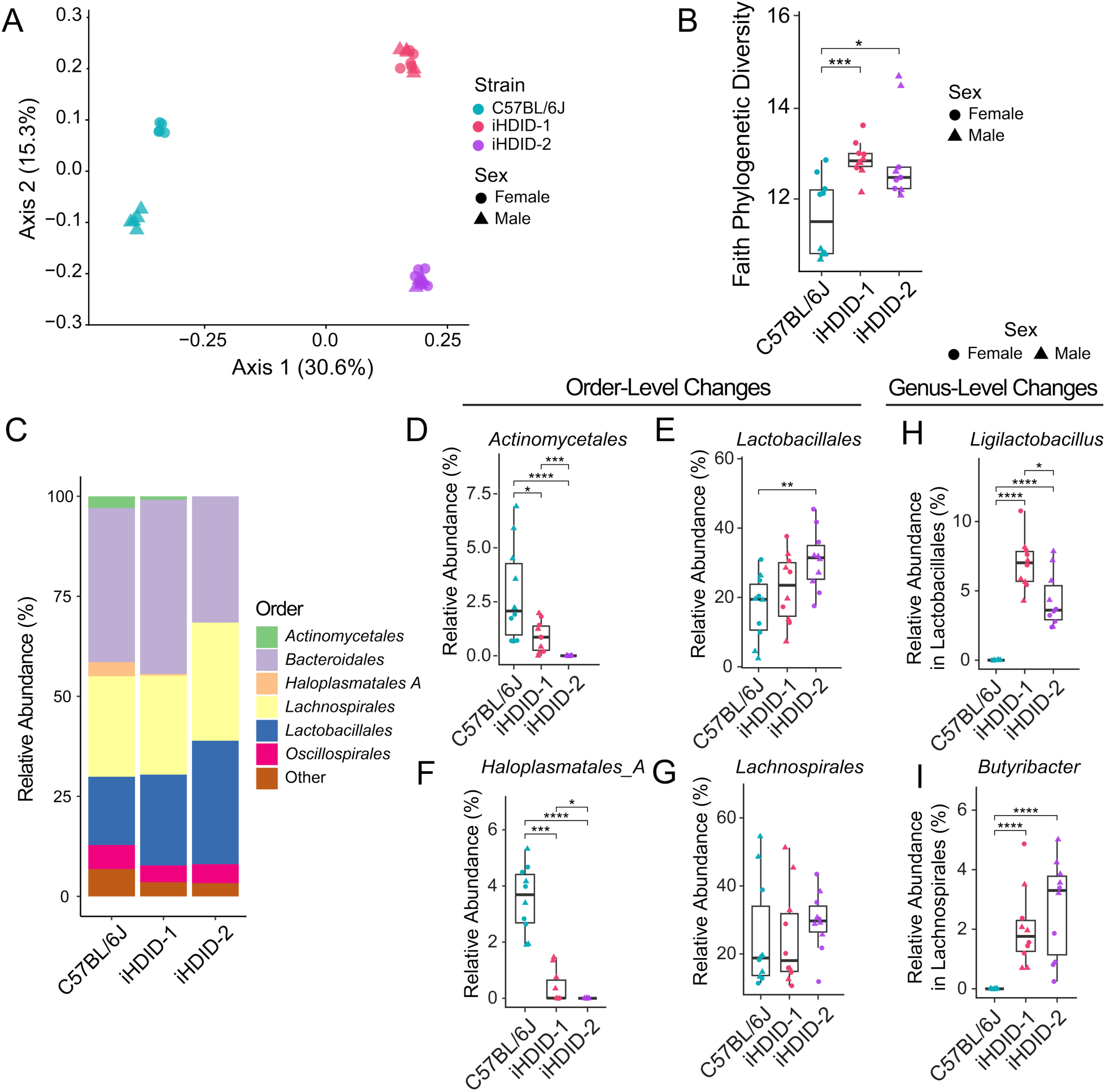
iHDIDs demonstrate shifts in gut microbiome beta diversity, alpha diversity, and family and genus level gut microbial composition compared to C57BL/6Js. **A)** Principal-coordinate analysis (PCoA) of Jaccard fraction metric illustrates a shift of the iHDID-1 and iHDID-2 baseline microbiome compared to C57BL/6J, as well as separation by sex within each strain. **B)** Faith’s phylogenetic diversity metrics demonstrate increased alpha diversity in iHDID-1s and iHDID-2s, as compared to C57BL/6J. **C)** Mosaic plots depicting the average composition of the gut microbiome at the order taxonomic level in iHDID-1, iHDID-2, and C57BL/6J. Relative abundance of orders **D)** *Actinomycetales*, **E)** *Lactobacillales*, **F)** *Haloplasmatales_A*, **G)** *Lachnospirales*, and genera **H)** *Ligilactobacillus*, I) *Butyribacter*. Wilcoxon rank sum tests with Benjamini–Hochberg corrections were used to evaluate significance, *p < 0.05,**p < 0.01, and ***p < 0.001.

At the order level, we saw significant decreases in abundance of *Actinomycetales* and *Haloplasmatales A* orders in both iHDID-1 (p=0.029, 0.000245) and iHDID-2s (p=0.000262, 0.000192) relative to C57BL/6J (Fig 6C-E). Contrastingly, we see that iHDID-2 had a significant increase in *Lactobacillales* abundance (p=0.012) (Fig 6C, F) and trend towards an increase in *Lachnospirales* (Fig 6C, G). Similarly, iHDID-1s trended upwards in relative abundance of both *Lactobacillales* and *Lachnospirales* orders (Fig 6C, F-G). Within the *Lactobacillales* order, at the genus level there was a significant increase in *Ligilactobacillus* in iHDID-1 (p=9.58e-05) and iHDID-2 (p=9.58e-05). (Fig 6H). In *Lachnospirales*, we further observed a significant increase in the butyrate-producing genus *Butyribacter* in both iHDID-1 and iHDID-2 strains (p=9.58e-05, 9.58e-05), relative to C57BL/6J (Fig 6I).

## Discussion

The iHDID mouse lines present a unique window into the genetic basis of AUD. Unexpectedly, our results using whole genome sequencing revealed a variety of de novo indel mutations implicated specifically in immune pathways concentrated in the iHDID mouse lines. These genetic alterations were accompanied by shifts in T cell populations, circulating cytokine levels, and behavioral responses to immune challenge. Furthermore, iHDID mice demonstrated anti-inflammatory shifts in gut microbial composition. Together, these results suggest that selective breeding based on drinking behavior may have additionally selected for immune dysfunction and gut microbial enrichment, occurring separately in two independently selected strains, and support the idea that baseline immune and gut microbial differences may play a role in risky drinking for genetically predisposed individuals.

Despite iHDID-1 and iHDID-2 sharing the same selection procedure, only ∼50% of the indels and SNPs were shared between iHDID-1 and iHDID-2 lines. The genetic discrepancies between iHDID-1 and iHDID-2 may explain subtle differences in their behaviors^42^, while mutations shared between both strains may drive their heightened alcohol consumption more broadly^8^.

Interestingly, the top enriched pathways in shared iHDID-1 and iHDID-2 mutations were related to immune signaling^43^, with the top pathway enrichment driven by a cluster of mutations in a family of zinc-finger proteins that respond to IFN/JAK/STAT signaling. Increases in IFN signaling at the transcriptomic level in the brain have been previously reported in rodent models of alcohol administration^44^, suggesting that the overrepresentation of mutations in zinc-finger genes warrants further investigation into how IFN signaling may play a role in regulating alcohol consumption.

Building on the observed genetic differences identified in the immune system, we also found alterations in peripheral immune cell composition in the iHDID mice. Specifically, splenocyte immunophenotyping revealed changes in T cell composition in the iHDID strains, with iHDIDs demonstrating significant increases in CD4+:CD8+ T cell ratios. Interestingly, the shift in T cell population proportions was more prominent in iHDID-2 mice, possibly reflective of the additional generations of selection that the iHDID-2 line underwent^8^. While the adaptive advantage of these shifts in T cell composition in the iHDID strains is unclear, activated CD8+ T cells have been previously reported to be elevated in patients with AUD^45,46^, suggesting that the iHDID depletion of CD8+ T cells may potentially serve as a compensatory mechanism for tolerating high alcohol consumption

Meanwhile, elevations in CD4+ T cells are seen in multiple autoimmune conditions and are known to be linked to higher inflammation^47–49^. Thus, the iHDIDs’ elevated CD4+ T cells could additionally suggest a baseline inflammatory state, a phenomenon which has been previously associated with increased drinking^50,51^. The alterations in immune cell composition were further accompanied by differences in circulating cytokine levels. Notably, the iHDID-1 and iHDID-2 mice showed elevations in distinct sets of cytokines, despite sharing similar perturbations at the genetic and cellular levels. Further, neither strain demonstrated a purely inflammatory cytokine profile, with both iHDID-1 and iHDID-2s having elevations in traditionally pro-inflammatory cytokines/chemokines^52,53^ (for example, IL-1B, MCP-1, IFN-g), as well as those considered to be more ‘regulatory’ or anti-inflammatory^52^ (for example, IL-10, IL-4, IL-13). These perturbations parallel the fact that patients with AUD demonstrate changes in circulating cytokine levels and support the idea that cytokines may serve a critical role in modulating inflammatory responses to alcohol^54–56^. Future studies should determine whether the baseline iHDID immune cell makeup and cytokine profile may impact inflammatory responses to alcohol consumption^57^.

Notably, the immune dysregulation was not just confined to cellular changes, but ultimately resulted in behavioral differences following immune stimulation. Specifically, the immune disruptions seen in the iHDIDs manifested in a unique behavioral phenotype during sickness, with both strains taking significantly longer to recover nesting behavior following immune challenge compared to controls. Notably, people with AUD experience higher rates of infections, including those of the respiratory and central nervous system^10,58,59^, as well as longer recovery times^10,58^. Despite the iHDID’s genetic predisposition towards heightened drinking, which might lead to a lower inflammatory response to ethanol challenge, the iHDIDs demonstrate a heightened inflammatory response to immune stimulation with CFA. The impaired ability of the iHDID mice to recover from immune challenge thus presents a compelling parallel to the immune deficits observed in AUD.

Recently, the gut microbiome has been implicated in AUD, both through alcohol-induced gut dysbiosis^24,60^ and in gut-brain axis communications modulating drinking behaviors^61–64^. Further, it is known that the gut microbiome plays a key role in the development and maturation of both the innate and adaptive immune systems. Thus, we also evaluated the baseline gut microbial compositions in the iHDID mice. Gut microbiota in the iHDIDs differed significantly from controls, with the iHDIDs demonstrating enhancements in the relative abundances of multiple beneficial bacteria and depletion of pathogenic bacteria, differences which have the potential to drive changes in immune response. Overall, both iHDID strains demonstrated increases in the relative abundance of genera which are known to produce neuroprotective, anti-inflammatory short chain fatty acid metabolites (*Ligilactobacillus* and *Butyribacter*)^65,66^. Further, the iHDID microbiomes are depleted in pathogenic bacteria from the *Haloplasmatales A* and *Actinomycetales* orders, which often drive inflammatory outcomes when elevated^67,68^. One potential explanation for the iHDIDs’ enriched gut microbial composition is that genetic selection for heightened alcohol consumption also selected for gut microbial compositions which could better withstand alcohol challenge. Alternatively, beneficial adaptation of gut microbial compositions may be a compensatory mechanism for the ongoing immune dysfunction in the iHDID mice, as has been observed in multiple other inflammatory conditions^69–72^. These compensatory shifts often favor bacteria which serve as short chain fatty acid producers, stimulators of regulatory T cells, and enhancers of mucosal immunity^69,71,72^. Future studies should explore whether the iHDID gut microbiome influences their drinking phenotype, towards the development of novel biomarkers and therapeutic strategies for AUD via probiotic supplementation or depletion of targeted gut microbiota.

While our study presents a broad investigation of genetic, immune, and gut microbial changes associated with a genetic predisposition towards heightened drinking, there were also several limitations. While the iHDIDs underwent multiple generations of selection, which likely plays a significant role in driving the heightened presence of mutations in immune genes we observed in WGS, it is important to point out that genetic drift may also have contributed. However, our use of two independently bred replicate lines (iHDID-1/iHDID-2) helps to mitigate this concern, as drift alone is less likely to produce the same shared mutations in both strains. Additionally, although we used HS/Npts (the iHDID founding strain) as one of our control-strains, they may not serve as an ideal control given their genetic diversity. Therefore, we additionally utilized C57BL/6Js due to their prominent use in alcohol research, allowing for more direct comparisons to existing literature. Finally, while our work focused on baseline characterizations in different high drinking strains, future studies should examine how these baselines change with alcohol administration.

Overall, our findings suggest that selective breeding based on drinking behaviors resulted in large-scale immune dysregulation. Since the iHDID mice serve as a genetic rodent model for a predisposition towards risky drinking, our results elucidate a relationship between the risk for alcohol use disorder (AUD) and baseline immune dysfunction. These immune perturbations contrast with seemingly beneficial differences in the baseline iHDID gut microbiome, raising the question of how the gut may drive drinking behaviors. This work provides support for future studies to better understand the iHDID immune system and gut microbiome, towards enabling the development of novel immune and gut microbial biomarkers for AUD-risk in genetically predisposed individuals, as well as revealing potential preventative/treatment strategies by reversing at-risk phenotypes. More broadly, our study sheds light unto the interactions between genetics, immune, and gut microbial influences that should be explored in other substance use disorders.

## Data Availability Statement

Data is deposited on github at the following link https://github.com/melamedlab/HDID.

## Code Availability Statement

Code is deposited on github at the following link https://github.com/melamedlab/HDID.

## Acknowledgements

We would like to acknowledge Robert Messing, Adron Harris, and Laura Ferguson for insightful discussions. We would also like to thank Richard Salinas at the Center for Biomedical Research Support at UT Austin for flow cytometry assistance. Further, we appreciate Sage Shaw and Holly Whittier from Dell Medical School Neurology and Susan Cushman from the Department of Neuroscience and the Waggoner Center for Alcohol and Addiction Research at UT Austin for their continued administrative support. “Figure 1 – Experimental Overview” was created in BioRender. Melamed, E. (https://BioRender.com/k4mk3ni) is licensed under CC BY 4.0.

## Supplement

**Supplemental Figure 1.**
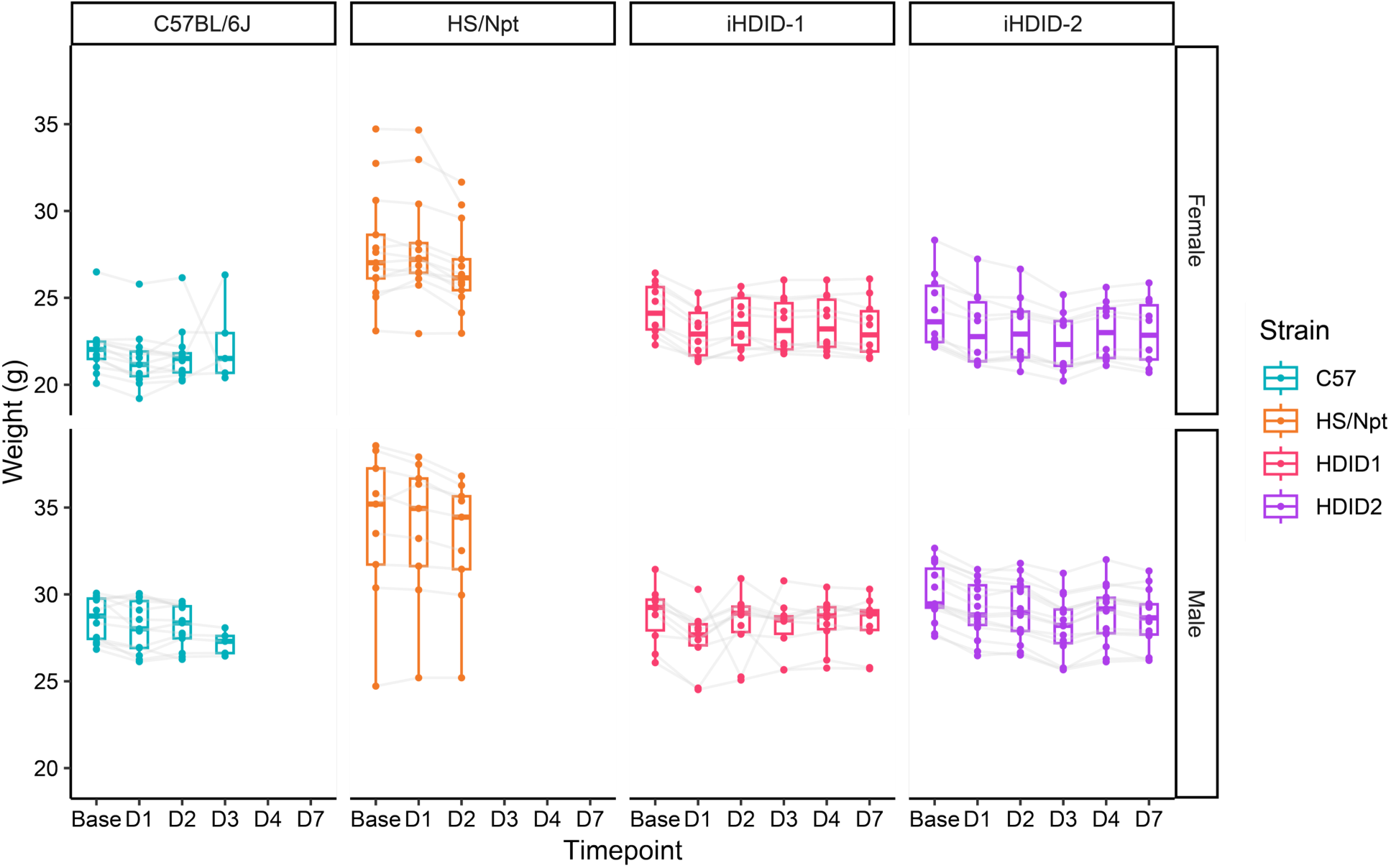
Body weights following immune stimulation across reported nesting sessions.

**Supplemental Figure 2.**
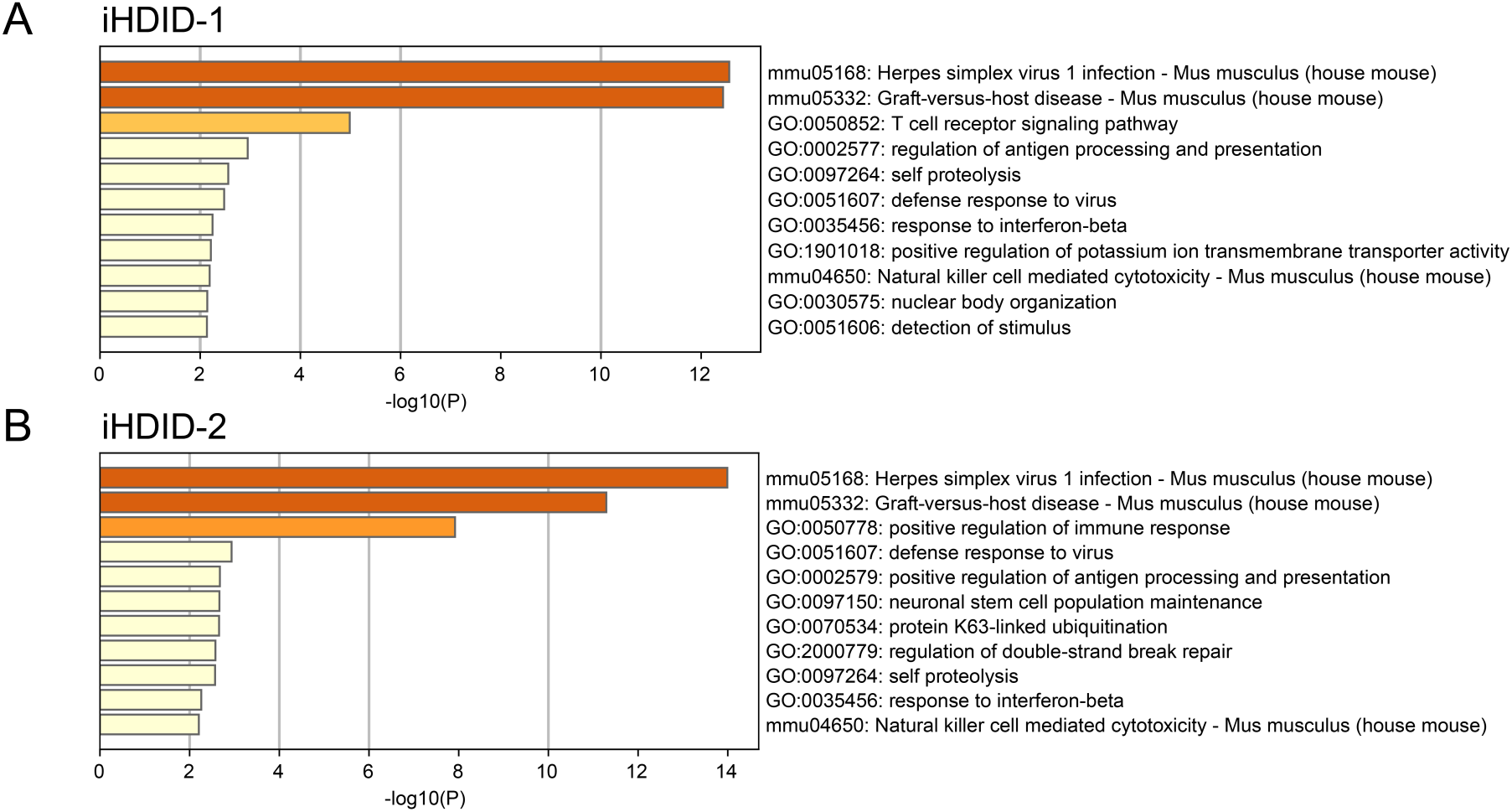
Pathways enrichment for de novo **A)** iHDID-1 and **B)** iHDID-2 mutations.

---

**Supplemental Table 1.** Flow cytometry panel.

| Target | Clone | Fluorophore | Manufacturer | Catalog Number | uL/test |
|---|---|---|---|---|---|
| CD8a | 53-67 | BUV615 | BD | 613004 | 1.25 |
| CD279 (PD-1) | 29F.1A12 | AF647 | Biolegend | 135230 | 0.5 |
| CD25 | PC61 | BUV395 | BD | 564022 | 1.25 |
| CD3 | 17A2 | BV711 | Biolegend | 100241 | 1.25 |
| CD4 | GK1.5 | BUV496 | BD | 612952 | 1.25 |
| CD45 | I3/2.3 | PE | Biolegend | 147712 | 2.5 |
| CD69 | H1.2F3 | BV605 | Biolegend | 104530 | 2.5 |
| Ly-6G | 1A8 | BV510 | Biolegend | 127633 | 2.5 |
| CD11b | M1/70 | BV650 | Biolegend | 101259 | 1.5 |
| CD193 (CCR3) | J073E5 | FITC | Biolegend | 144510 | 1 |
| CD170 (Singlec-F) | S17007L | PerCP/Cy5.5 | Biolegend | 155525 | 1.25 |
| FOXP3 | MF-14 | BV421 | Biolegend | 126419 | 2.5 |
| Ki-67 | 16A8 | AF700 | Biolegend | 652419 | 0.25 |
| Viability |  | Zombie NIR | Biolegend | 423105 | 1 |

**Supplemental Table 2.** Complete Index of Cytokines Measured in Multiplexing. Eotaxin (CCL11) = Eosinophil chemotactic protein; G-CSF (CSF-3) = granulocyte colony-stimulating factor; GM-CSF = granulocyte-macrophage colony-stimulating factor; GROα (CXCL1 / KC / CINC-1) = growth-regulated oncogene alpha / keratinocyte-derived chemokine / cytokine-induced neutrophil chemoattractant-1; GROβ (CXCL2 / MIP-2 / CINC-3) = growth-regulated oncogene beta / macrophage inflammatory protein-2 / cytokine-induced neutrophil chemoattractant-3; IFN-γ = interferon gamma; IL-1α = interleukin-1 alpha; IL-1β = interleukin-1 beta; IL-2 = interleukin-2; IL-3 = interleukin-3; IL-4 = interleukin-4; IL-5 = interleukin-5; IL-6 = interleukin-6; IL-7 = interleukin-7; IL-9 = interleukin-9; IL-10 = interleukin-10; IL-12 (p40) = interleukin-12 p40 subunit; IL-12 (p70) = interleukin-12 p70 heterodimer; IL-13 = interleukin-13; IL-15 = interleukin-15; IL-17 = interleukin-17; IP-10 (CXCL10) = interferon gamma-induced protein 10; LIF = leukemia inhibitory factor; LIX = lipopolysaccharide-induced CXC chemokine (CXCL5); MCP-1 (CCL2) = monocyte chemoattractant protein-1; M-CSF = macrophage colony-stimulating factor; MIG (CXCL9) = monokine induced by gamma interferon; MIP-1α (CCL3) = macrophage inflammatory protein-1 alpha; MIP-1β (CCL4) = macrophage inflammatory protein-1 beta; RANTES (CCL5) = regulated upon activation, normal T cell expressed and secreted; TNF-α = tumor necrosis factor alpha; VEGF-A = vascular endothelial growth factor A.

| **Measured Cytokines** |  |  |  |
|---|---|---|---|
| Eotaxin (CCL11) | IL-2 | IL-12 (p40) | MCP-1 (CCL2) |
| G-CSF (CSF-3) | IL-3 | IL-12 (p70) | M-CSF |
| GM-CSF | IL-4 | IL-13 | MIG (CXCL9) |
| GROα (CXCL1 / KC / CINC-1) | IL-5 | IL-15 | MIP-1α (CCL3) |
| GROβ (CXCL2 / MIP-2 / CINC-3) | IL-6 | IL-17 | MIP-1β (CCL4) |
| IFN-γ | IL-7 | IP-10 (CXCL10) | RANTES (CCL5) |
| IL-1α | IL-9 | LIF | TNF-α |
| IL-1β | IL-10 | LIX | VEGF-A |

## References

1. National Institute on Alcohol Abuse and Alcoholism (NIAAA). Alcohol Use Disorder: From Risk to Diagnosis to Recovery.

2. Verhulst, B., Neale, M. C. & Kendler, K. S. The heritability of alcohol use disorders: a meta-analysis of twin and adoption studies. Psychol. Med. 45, 1061–1072 (2015).

3. Deak, J. D., Miller, A. P. & Gizer, I. R. Genetics of Alcohol Use Disorder: A Review. Curr. Opin. Psychol. 27, 56–61 (2019).

4. Enoch, M.-A. & Albaugh, B. J. Review: Genetic and environmental risk factors for alcohol use disorders in American Indians and Alaskan Natives. Am. J. Addict. 26, 461–468 (2017).

5. Enoch, M.-A. The Role of Early Life Stress as a Predictor for Alcohol and Drug Dependence. Psychopharmacology (Berl.) 214, 17–31 (2011).

6. Keyes, K. M., Hatzenbuehler, M. L. & Hasin, D. S. Stressful life experiences, alcohol consumption, and alcohol use disorders: the epidemiologic evidence for four main types of stressors. Psychopharmacology (Berl.) 218, 1–17 (2011).

7. Brady, K. T. & Back, S. E. Childhood Trauma, Posttraumatic Stress Disorder, and Alcohol Dependence. Alcohol Res. Curr. Rev. 34, 408–413 (2012).

8. Crabbe, J. C. et al. Progress in a replicated selection for elevated blood ethanol concentrations in HDID mice. Genes Brain Behav. 13, 236–246 (2014).

9. Pasala, S., Barr, T. & Messaoudi, I. Impact of Alcohol Abuse on the Adaptive Immune System. Alcohol Res. Curr. Rev. 37, 185–197 (2015).

10. Szabo, G. & Saha, B. Alcohol’s Effect on Host Defense. Alcohol Res. Curr. Rev. 37, 159–170 (2015).

11. Hitzemann, R. et al. Alignment of the transcriptome with individual variation in animals selectively bred for High Drinking-In-the-Dark (HDID). Alcohol 60, 115–120 (2017).

12. Ferguson, L. B. et al. Dissecting Brain Networks Underlying Alcohol Binge Drinking Using a Systems Genomics Approach. Mol. Neurobiol. 56, 2791–2810 (2019).

13. Ferguson, L. B. et al. Genome-Wide Expression Profiles Drive Discovery of Novel Compounds that Reduce Binge Drinking in Mice. Neuropsychopharmacol. Off. Publ. Am. Coll. Neuropsychopharmacol. 43, 1257–1266 (2018).

14. Ozburn, A. R. et al. Effects of Pharmacologically Targeting Neuroimmune Pathways on Alcohol Drinking in Mice Selectively Bred to Drink to Intoxication. Alcohol. Clin. Exp. Res. 44, 553–566 (2020).

15. Savarese, A. M. et al. Targeting the Glucocorticoid Receptor Reduces Binge-Like Drinking in High Drinking in the Dark (HDID-1) Mice. Alcohol. Clin. Exp. Res. 44, 1025–1036 (2020).

16. Crabbe, J. C. et al. Tetracycline derivatives reduce binge alcohol consumption in High Drinking in the Dark mice. Brain Behav. Immun. - Health 4, 100061 (2020).

17. Grigsby, K. B. et al. Effects of Tacrolimus and Other Immune Targeting Compounds on Binge-Like Ethanol Drinking in High Drinking in the Dark Mice. Neurosci. Insights 15, 2633105520975412 (2020).

18. Savarese, A. M. et al. Corticosterone Levels and Glucocorticoid Receptor Gene Expression in High Drinking in the Dark Mice and Their Heterogeneous Stock (HS/NPT) Founder Line. Front. Behav. Neurosci. 16, 821859 (2022).

19. Grigsby, K. B. et al. Preclinical and clinical evidence for suppression of alcohol intake by apremilast. J. Clin. Invest. 133, e159103 (2023).

20. Mayfield, J., Ferguson, L. & Harris, R. A. Neuroimmune signaling: a key component of alcohol abuse. Curr. Opin. Neurobiol. 23, 513–520 (2013).

21. Ghezzi, L., Cantoni, C., Pinget, G. V., Zhou, Y. & Piccio, L. Targeting the gut to treat multiple sclerosis. J. Clin. Invest. 131, e143774 (2021).

22. Marano, G. et al. The Microbiota-Gut-Brain Axis: Psychoneuroimmunological Insights. Nutrients 15, 1496 (2023).

23. Salvo-Romero, E., Stokes, P. & Gareau, M. G. Microbiota-immune interactions: from gut to brain. LymphoSign J. 7, 1–23 (2020).

24. Qamar, N. et al. Meta-analysis of alcohol induced gut dysbiosis and the resulting behavioral impact. Behav. Brain Res. 376, 112196 (2019).

25. Zheng, D., Liwinski, T. & Elinav, E. Interaction between microbiota and immunity in health and disease. Cell Res. 30, 492–506 (2020).

26. Doran, A. G. et al. Deep genome sequencing and variation analysis of 13 inbred mouse strains defines candidate phenotypic alleles, private variation and homozygous truncating mutations. Genome Biol. 17, 167 (2016).

27. Keane, T. M. et al. Mouse genomic variation and its effect on phenotypes and gene regulation. Nature 477, 289–294 (2011).

28. Discovery Assays. Eve Technologies https://www.evetechnologies.com/discovery-assays-2/.

29. Deacon, R. M. Assessing nest building in mice. Nat. Protoc. 1, 1117–1119 (2006).

30. Remmers, B. et al. Mu opioid receptors expressed in striatal D2 medium spiny neurons have divergent contributions to cocaine and morphine reward. Neuroscience 568, 273–284 (2025).

31. Lleal, M. et al. A single faecal microbiota transplantation modulates the microbiome and improves clinical manifestations in a rat model of colitis. EBioMedicine 48, 630–641 (2019).

32. Bolyen, E. et al. Reproducible, interactive, scalable and extensible microbiome data science using QIIME 2. Nat. Biotechnol. 37, 852–857 (2019).

33. Callahan, B. J. et al. DADA2: High-resolution sample inference from Illumina amplicon data. Nat. Methods 13, 581–583 (2016).

34. McDonald, D. et al. Greengenes2 unifies microbial data in a single reference tree. Nat. Biotechnol. 42, 715–718 (2024).

35. Rhodes, J. S. et al. Mouse inbred strain differences in ethanol drinking to intoxication. Genes Brain Behav. 6, 1–18 (2007).

36. Bryant, C. D. The blessings and curses of C57BL/6 substrains in mouse genetic studies. Ann. N. Y. Acad. Sci. 1245, 31–33 (2011).

37. Sharpe, A. H. & Pauken, K. E. The diverse functions of the PD1 inhibitory pathway. Nat. Rev. Immunol. 18, 153–167 (2018).

38. Wherry, E. J. & Kurachi, M. Molecular and cellular insights into T cell exhaustion. Nat. Rev. Immunol. 15, 486–499 (2015).

39. Ganal, S. C. et al. Priming of Natural Killer Cells by Nonmucosal Mononuclear Phagocytes Requires Instructive Signals from Commensal Microbiota. Immunity 37, 171–186 (2012).

40. Ivanov, I. I. et al. Induction of intestinal Th17 cells by segmented filamentous bacteria. Cell 139, 485–498 (2009).

41. Gensollen, T., Iyer, S. S., Kasper, D. L. & Blumberg, R. S. How colonization by microbiota in early life shapes the immune system. Science 352, 539–544 (2016).

42. Savarese, A. M., Ozburn, A. R., Barkley-Levenson, A. M., Metten, P. & Crabbe, J. C. The impact of Drinking in the Dark (DID) procedural manipulations on ethanol intake in High Drinking in the Dark (HDID) mice. Alcohol 93, 45–56 (2021).

43. Blednov, Y. A. et al. Neuroimmune regulation of alcohol consumption: Behavioral validation of genes obtained from genomic studies. Addict. Biol. 17, 108–120 (2012).

44. Ferguson, L. B., Roberts, A. J., Mayfield, R. D. & Messing, R. O. Blood and brain gene expression signatures of chronic intermittent ethanol consumption in mice. PLOS Comput. Biol. 18, e1009800 (2022).

45. Zuluaga, P. et al. Over-expression of CD8+ T-cell activation is associated with decreased CD4+ cells in patients seeking treatment of Alcohol Use Disorder. Drug Alcohol Depend. 180, 7–13 (2017).

46. Fujigaki, J. L. Z. et al. Alterations in Activation, Cytotoxic Capacity and Trafficking Profile of Peripheral CD8 T Cells in Young Adult Binge Drinkers. PLOS ONE 10, e0132521 (2015).

47. Skapenko, A., Leipe, J., Lipsky, P. E. & Schulze-Koops, H. The role of the T cell in autoimmune inflammation. Arthritis Res. Ther. 7 Suppl 2, S4–14 (2005).

48. Raphael, I., Nalawade, S., Eagar, T. N. & Forsthuber, T. G. T cell subsets and their signature cytokines in autoimmune and inflammatory diseases. Cytokine 74, 5–17 (2015).

49. Buckner, J. H. Mechanisms of impaired regulation by CD4+CD25+FOXP3+ regulatory T cells in human autoimmune diseases. Nat. Rev. Immunol. 10, 849–859 (2010).

50. Robinson, G. et al. Chapter Two - Neuroimmune Pathways in Alcohol Consumption: Evidence from Behavioral and Genetic Studies in Rodents and Humans. in Neuroimmune Signaling in Drug Actions and Addictions (eds Cui, C., Shurtleff, D. & Harris, R. A.) vol. 118 13–39 (Academic Press, 2014).

51. Blednov, Y. A. et al. Activation of inflammatory signaling by lipopolysaccharide produces a prolonged increase of voluntary alcohol intake in mice. Brain. Behav. Immun. 25, S92–S105 (2011).

52. Pranzatelli, M. R. Advances in Biomarker-Guided Therapy for Pediatric-and Adult-Onset Neuroinflammatory Disorders: Targeting Chemokines/Cytokines. Front. Immunol. 9, 557 (2018).

53. Zídek, Z., Anzenbacher, P. & Kmoníčková, E. Current status and challenges of cytokine pharmacology. Br. J. Pharmacol. 157, 342–361 (2009).

54. Adams, C., Conigrave, J. H., Lewohl, J., Haber, P. & Morley, K. C. Alcohol use disorder and circulating cytokines: A systematic review and meta-analysis. Brain. Behav. Immun. 89, 501–512 (2020).

55. Crews, F. T., Lawrimore, C. J., Walter, T. J. & Coleman, L. G. The role of neuroimmune signaling in alcoholism. Neuropharmacology 122, 56–73 (2017).

56. Roberto, M., Patel, R. R. & Bajo, M. Ethanol and Cytokines in the Central Nervous System. in The Neuropharmacology of Alcohol (eds Grant, K. A. & Lovinger, D. M.) 397–431 (Springer International Publishing, Cham, 2018). doi:10.1007/164_2017_77.

57. Marshall, S. A., McKnight, K. H., Blose, A. K., Lysle, D. T. & Thiele, T. E. Modulation of Binge-like Ethanol Consumption by IL-10 Signaling in the Basolateral Amygdala. J. Neuroimmune Pharmacol. Off. J. Soc. NeuroImmune Pharmacol. 12, 249–259 (2017).

58. Trevejo-Nunez, G., Kolls, J. K. & de Wit, M. Alcohol Use As a Risk Factor in Infections and Healing. Alcohol Res. Curr. Rev. 37, 177–184 (2015).

59. Molina, P. E., Happel, K. I., Zhang, P., Kolls, J. K. & Nelson, S. Focus On: Alcohol and the Immune System. Alcohol Res. Health 33, 97–108 (2010).

60. Bala, S., Marcos, M., Gattu, A., Catalano, D. & Szabo, G. Acute Binge Drinking Increases Serum Endotoxin and Bacterial DNA Levels in Healthy Individuals. PLoS ONE 9, e96864 (2014).

61. Bajaj, J. S. et al. A Randomized Clinical Trial of Fecal Microbiota Transplant for Alcohol Use Disorder. Hepatology 73, 1688–1700 (2021).

62. Wolstenholme, J. T. et al. Reduced alcohol preference and intake after fecal transplant in patients with alcohol use disorder is transmissible to germ-free mice. Nat. Commun. 13, 6198 (2022).

63. Melamed, E. et al. Alcohol, aging, and the gut microbiome: Intersections of immunity, barrier dysfunction, and disease. Alcohol 128, 1–12 (2025).

64. Hofford, R. S. & Kiraly, D. D. Clinical and Preclinical Evidence for Gut Microbiome Mechanisms in Substance Use Disorders. Biol. Psychiatry 95, 329–338 (2024).

65. Zou, Y., et al. *Butyribacter intestini* gen. nov., sp. nov., a butyric acid-producing bacterium of the family *Lachnospiraceae* isolated from human faeces, and reclassification of *Acetivibrio ethanolgignens* as *Acetanaerobacter ethanolgignens* gen. nov., comb. nov. Syst. Appl. Microbiol. 44, 126201 (2021).

66. Wang, Y. et al. Melatonin ameliorates bronchopulmonary dysplasia by modulating the NF-κB pathway via the gut microbiota-short-chain fatty acid axis. Int. Immunopharmacol. 167, 115730 (2025).

67. Wang, J.-G., Dou, H.-H. & Liang, Q.-Y. Impact of Gut Microbiota and Inflammatory Cytokines on Immune Thrombocytopenia. Eur. J. Haematol. 114, 120–128 (2025).

68. Binda, C. et al. Actinobacteria: A relevant minority for the maintenance of gut homeostasis. Dig. Liver Dis. 50, 421–428 (2018).

69. Scher, J. U. et al. Expansion of intestinal Prevotella copri correlates with enhanced susceptibility to arthritis. eLife 2, e01202 (2013).

70. Wu, H.-J. & Wu, E. The role of gut microbiota in immune homeostasis and autoimmunity. Gut Microbes 3, 4–14 (2012).

71. Cekanaviciute, E. et al. Gut bacteria from multiple sclerosis patients modulate human T cells and exacerbate symptoms in mouse models. Proc. Natl. Acad. Sci. 114, 10713–10718 (2017).

72. Jangi, S. et al. Alterations of the human gut microbiome in multiple sclerosis. Nat. Commun. 7, 12015 (2016).

